# Comparing principles of temporal lobe organization across humans and chimpanzees using connectivity gradients

**DOI:** 10.64898/2026.12.15.774346

**Authors:** Guilherme Blazquez Freches, Katherine L. Bryant, Koen Haak, Christian F. Beckmann, Rogier B. Mars

## Abstract

The human temporal lobe differs from that of other primates in size and in white matter connections, most notably the extension of the arcuate fascicle into the temporal lobe. Whether these differences change the large-scale organization of the whole temporal lobe is not known. We compared temporal lobe organization in humans (n = 30) and chimpanzees (n = 25) using connectivity gradients from diffusion MRI tractography. We built connectivity blueprints describing how each temporal lobe vertex connects to 20 tracts reconstructed identically in both species, and computed gradients with Laplacian eigenmaps within each species and in a joint cross-species embedding. A dorsal-ventral first gradient was present in both species and in the joint embedding, although human vertices covered a narrower range along it. A third human gradient, centered on the posterior middle temporal gyrus (pMTG) and dominated by the arcuate fascicle, was lateralized and had no counterpart in the chimpanzee. In the joint embedding, the second gradient separated the species almost completely, with its human end centered on the pMTG. These results suggest that the arcuate fascicle connection to the pMTG, present but weaker in the chimpanzee, became a principal axis of temporal lobe organization in the human lineage.

---

The question of how the human brain supports unique human cognitive abilities, such as advanced tool use, conceptual reasoning, and language, is one of the most fundamental in neuroscience. This has led to a search for aspects of brain organization that are specific to our species. Indeed, while the human brain follows the overall organizational principles of that of other primates, it also has species-specific features (Heilbronner et al., 2026; Passingham, 2021; Preuss, 2011). Such differences can take many forms, including changes in size of specific brain regions, the number of brain regions, and connectivity (Krubitzer and Kaas, 2005), all of which have been reported for the human brain in comparison to that of non-human primates (Mars et al., 2017).

Although traditionally most discussions of uniquely human brain organization focus on the prefrontal cortex (Donahue et al., 2018; Passingham and Smaers, 2014), recently the temporal cortex has emerged as a locus of human-specific adaptations. The human temporal lobe is both exceptionally large in absolute volume (Rilling and Seligman, 2002) and in comparison to the size of its input regions (Braunsdorf et al., 2021). Most prominently, the human temporal lobe is associated with a unique profile of connectivity. Rilling and colleagues (2008) were first to demonstrate that the arcuate fascicle, a white matter tract traditionally associated with language, extends much further into the temporal lobe in humans than in non-human primates. This extended temporal connectivity has subsequently been shown to not simply be due to the increased size of the temporal lobe (Eichert et al., 2020). Moreover, the extended arcuate consists of increases in connections between the parietal and temporal, rather than only frontal and temporal lobes (Sierpowska et al., 2022). Other changes in connectivity, including increased complexity of inferior longitudinal fibers (Latini et al., 2017; Roumazeilles et al., 2020; Bryant et al., 2025), have also been described for the human temporal lobe.

While these comparative findings point to significant reorganization, they often focus on single tracts or gross morphological changes. A fundamental, unanswered question is whether the *intrinsic organizational principles* of the entire temporal lobe, as defined by its complete connectivity profile, have been modified in the lineage leading to humans. Connectivity has been used to study overlapping gradients of brain organization, which serve to illustrate large-scale topological principles of the internal organization of a larger part of the brain (Haak and Beckmann, 2020; Margulies et al., 2016). For the human temporal lobe connectivity gradients have been used to identify overlapping modes of organization, including a dorsal-ventral gradient and one radiating from the temporal endpoints of the arcuate fasciculus (Blazquez Freches et al., 2020). Similar results were obtained by Vos de Wael and colleagues (2021), who showed that temporal cortex connectivity gradients are associated with changes in *in vivo* measures of cortical myelin and cytoarchitectural gradients.

The present study aims to bring together the search for common and divergent connectivity principles in the primate temporal lobe with earlier work that used connectivity gradients to characterize principles of human temporal lobe organization. We directly compare the organizational principles of the temporal lobe in chimpanzees and humans and test the hypothesis that alongside conserved organizational gradients shared between the species, the human temporal lobe possesses a novel, species-specific gradient related to the expansion of the language network.

To achieve this, we employed connectivity gradients as a data-driven technique that maps the principal axes of connectivity change across a cortical area. This approach allows us to reduce complex brain connectivity patterns into a low-dimensional organizational framework. By creating a common tract space across humans and chimpanzees (Mars et al., 2018b) we are able to place both species in the same embedding space. We leverage the availability of comparative white matter connectivity atlases based on diffusion MRI tractography in the human and chimpanzee (Bryant et al., 2025, 2020) and calculate same-species and cross-species temporal lobe connectivity gradients using Laplacian eigenmapping (Blazquez Freches et al., 2021; Haak et al., 2018). This allows us to quantify whether the established principles of temporal lobe organization in the human brain are present in the chimpanzee, or whether the previously identified differences in between-species connectivity have led to uniquely human principles of organization.

## Methods

### Data

Thirty human subjects (16 female, ages 22-35) were selected from the *in vivo* diffusion MRI data provided by the Human Connectome Project (HCP), WU-Minn Consortium (Principal Investigators: David Van Essen and Kamil Ugurbil; 1U54MH091657) funded by 16 NIH Institutes and Centers and the McDonnell Center for Systems Neuroscience at Washington University (Van Essen et al., 2013). HCP data were acquired using protocols approved by the Washington University institutional review board; informed consent was obtained from all participants. Minimally preprocessed datasets from the Q2 public data release were used. Data acquisition and preprocessing methods have been previously described (Glasser et al., 2013; Sotiropoulos et al., 2013). Briefly, 1.25 mm isotropic resolution diffusion-weighted data were collected on a 3T Siemens Skyra scanner with a slice-accelerated gradient echo EPI readout. *Q*-space sampling included 3 shells at *b* = 1000, 2000, and 3000 s/mm^2^. Ninety diffusion encoding gradient directions and 6 b = 0s were obtained twice for each shell, with the phase-encoding direction reversed.

Chimpanzee (*Pan troglodytes*; n=25, 26 ± 11 yrs, all female) MR scans were obtained from an archive hosted by the National Chimpanzee Brain Resource. Scans were acquired prior to the 2015 implementation of U.S. Fish and Wildlife Service and National Institutes of Health regulations governing research with chimpanzees. All the scans reported here were collected under anaesthesia as part of a grant to study aging in female primates, were completed by 2012, and have been used in previous studies (Autrey et al., 2014; Bryant et al., 2025, 2020, 2019; Mars et al., 2019). Chimpanzees were housed at the Emory National Primate Research Center (ENPRC, Atlanta, Georgia, USA) and all procedures were carried out in accordance with protocols approved by the ENPRC and the Emory University Institutional Animal Care and Use Committee (IACUC approval #YER-2001206).

Briefly, anatomical and diffusion MR scans were acquired *in vivo* in a Siemens 3T Trio scanner (Siemens Medical System, Malvern, PA, USA). Diffusion-weighted MRI data were collected with a single-shot, pulsed-gradient spin-echo echo-planar imaging sequence. Parameters were as follows: 41 slices were scanned at a voxel size of 1.8 mm^3^, TR/TE: 5900 ms/86 ms, matrix size: 72×128. Two diffusion-weighted images were acquired for each of 60 diffusion directions (b=1000 s/mm^2^), each with one of the possible left–right phase-encoding directions and 8 averages, allowing for correction of susceptibility-related distortion (Andersson et al., 2003). For each averaged diffusion-weighted image, six images without diffusion weighting (b = 0 s/mm^2^) were also acquired.

Diffusion-weighted images were processed using FSL, using FMRIB’s Diffusion Toolbox and bedpostX (Behrens et al., 2007). For both species, high resolution MPRAGE images were also acquired and the Freesurfer-based HCP pipeline was used to create cortical surface representations (Glasser et al., 2013). Individual chimpanzee surfaces were resampled to the 20k_fs_LR mesh of the ChimpYerkes29 template and human surfaces to the 32k_fs_LR mesh.

### Blueprint creation

Connectivity blueprints, i.e., surface-based representations of the grey matter connectivity of the major white matter fiber tracts were created for both species. This was done following procedures developed by Mars et al. (2018b) and implemented in FSL’s XTRACT tool (Warrington et al., 2020). In brief, probabilistic tractography (Jbabdi et al., 2012) was performed to reconstruct the following white matter tracts: anterior commissure (AC), arcuate fascicle (AF), acoustic radiation (AR), peri-genual, dorsal, and temporal subdivisions of the cingulum bundle (CBP, CBD, and CBT), corticospinal tract (CST), frontal aslant (FA), forceps major (FMA), forceps minor (FMI), fornix (FX), inferior fronto-occipital fascicle (IFOF), inferior longitudinal fascicle (ILF), middle longitudinal fascicle (MDLF), optic radiation (OR), first, second, and third branches of the superior longitudinal fascicle (SLF I, SLF II, and SLF III), uncinate fascicle (UF), and vertical occipital fascicle (VOF). Each tract was reconstructed using a previously established series of standardized recipes based on anatomical landmarks and in an analogous manner in the two species (cf. Bryant et al. (2025)). In effect, these data constitute a tract*brain matrix of volumetric tract reconstructions. A second tractography seeding was performed from the cortical sheet to the brain volume, seeding 1,000 streamlines from each vertex of the mid-thickness surface (32,492 vertices per hemisphere on the human 32k_fs_LR mesh and 20,252 on the chimpanzee 20k_fs_LR mesh), creating a cortex*brain connectivity matrix. Matrix multiplication was then performed, after thresholding each tract map at 0.001, to create the cortex*tract connectivity blueprint, which formed the input of the next analysis step. Blueprints were created for each subject and then averaged within species to create a species-specific blueprint. Each vertex’s connectivity profile in the average blueprint was normalised to sum to one across the 20 tracts. An important detail in this framework is that the final species-averaged connectivity blueprint was composed by the concatenation of both hemispherical blueprints. This allowed us later to compare results both across hemispheres and species.

### Temporal lobe Mask Creation

Masks were created following the definition of Blazquez Freches and colleagues (2020) for humans and of Bryant and colleagues (Bryant et al., 2019; Bryant and Preuss, 2018) for chimpanzees. For humans, a temporal cortex region-of-interest (ROI) was created onto the MNI standard space cortical surface of each hemisphere by merging all individual temporal subregions (superior, middle, and inferior temporal gyri, banks of the superior temporal sulcus, fusiform gyrus, transverse temporal gyrus and temporal pole) from the aparc segmentation (Desikan et al., 2006) and keeping those vertices that were assigned to any of the temporal subregions in at least 95% of the subjects in the HCP test-retest dataset. As in Blazquez Freches et al. (2020), entorhinal and parahippocampal cortices were not included. For chimpanzees, the posterior limit was delineated at the descending ramus of the superior temporal sulcus, which approximates the boundary between the unimodal extrastriate cortex and the multimodal association cortex. The final masks contained 4,422 (left) and 4,338 (right) vertices in the human and 2,713 (left) and 2,950 (right) vertices in the chimpanzee.

### Gradient Computation via Laplacian Eigenmapping

In order to investigate the principles of temporal lobe organisation, we calculated connectivity gradients using Laplacian eigenmaps (Belkin and Niyogi, 2002). We employed this technique as it identifies overlapping modes of connectivity variation across a region of interest and is particularly suitable for our purpose because it preserves local affinities. This reflects a dual principle of brain organisation comprising both large-scale gradients and local clusters of homogeneous connectivity. Our general pipeline, which formed the basis of both the within-species and cross-species analyses, involved three core steps. First, we constructed an affinity matrix from an input connectivity blueprint by calculating the similarity between the connectivity profiles of every pair of vertices using the η² coefficient (Cohen et al., 2008). We subsequently transformed the dense affinity matrix into a sparse, weighted graph using a k-nearest neighbours approach, setting *k* to the minimum value required to ensure a single connected component (k = 5 for the human, k = 4 for the chimpanzee and k = 5 for the cross-species graph). Finally, we performed a generalized eigen-decomposition on the graph Laplacian to derive the eigenvectors, which represent the connectivity gradients (von Luxburg, 2007). This approach was previously used on the cortex*brain connectivity matrices in Blazquez Freches et al. (2021, 2020), but now the starting point became the connectivity blueprints, since this common space allows for cross species comparisons (Mars et al., 2018b).

A central component of our analysis was a data-driven selection of the optimal number of gradients. For both the within-species and cross-species analyses, we computed gradients for a range of dimensionalities (1 to 10). For each dimensionality, we calculated a reconstruction score as the Pearson correlation, across all pairs of profiles, between the original η² affinity matrix and an η² affinity matrix computed from the profiles’ coordinates in the low-dimensional gradient space. We selected the optimal dimensionality by identifying the point of diminishing returns, i.e., when the improvement in the reconstruction score fell below a predefined threshold (0.1) or the score decreased. This procedure ensured that the retained gradients provided the most parsimonious yet comprehensive representation of the data’s organisational structure. We stopped at the first dimensionality that met this criterion, even where a later gradient raised the score again, so that the same rule applied to all three analyses and the number of gradients stayed small enough to interpret. The remaining gradients are shown in the Supplementary Material.

To establish the organisational principles within each species independently, we applied the general gradient computation pipeline, including the data-driven dimensionality selection, to each species’ average full-resolution blueprint. For the human blueprints, our dimensionality estimation yielded an optimal number of 3 gradients, whereas on the chimpanzee data, the estimated ideal representation was 2 gradients. We then projected these resulting gradients back onto their original surfaces for visualisation.

To directly compare organisational principles across species, we adapted the general pipeline to create a single, shared embedding space. This required two additional steps before we applied the core pipeline.

The first additional step is an asymmetric K-Means downsampling. A direct comparison between species was challenged by differences in the number of cortical vertices (4,422 and 4,338 temporal lobe vertices in the left and right human hemispheres vs. 2,713 and 2,950 in the chimpanzee), a discrepancy that risked biasing the joint embedding space towards the organisational principles of the human brain. To address this, we downsampled the human data to match the dimensionality of the chimpanzee data. We used the number of vertices in the chimpanzee temporal lobe to define the number of clusters, *k*, for a k-means clustering algorithm, separately for each hemisphere (k = 2,713 for the left and k = 2,950 for the right hemisphere). Clustering used Euclidean distances between the 20-tract connectivity profiles, k-means++ initialisation and a fixed random seed (scikit-learn). This algorithm grouped the thousands of human vertices into *k* clusters based on their connectivity profiles, after which we calculated the center of each cluster, the centroid, which represents the average connectivity profile of all vertices assigned to it. The procedure yielded a set of *k* human centroid profiles, creating a downsampled human representation numerically equivalent to the *k* original chimpanzee vertex profiles. To validate our approach, we needed to confirm the preservation of the data’s fundamental similarity structure. To this end, we calculated the Pearson correlation between the pairwise similarity matrix from the original, high-resolution blueprint and the similarity matrix from a new, simplified blueprint where each original vertex was represented by its assigned cluster’s centroid. A high value of correlation would confirm the preservation of relationships between vertices in the downsampled dataset. We also computed the share of the variance of the human vertex profiles retained by the centroids: one minus the sum of squared differences between each vertex profile and the profile of its centroid, divided by the total sum of squares of the vertex profiles around their mean.

The second additional step is Concatenation. Following the downsampling and validation, we concatenated the downsampled human data (the *k* centroid profiles) and the original, full-resolution chimpanzee data (the *k* vertex profiles) into a single feature matrix. Both hemispheres of both species entered this matrix together, giving a single joint embedding of 11,326 connectivity profiles.

We then applied the general Laplacian eigenmapping pipeline, including the data-driven dimensionality selection, to this combined matrix. For the cross-species analysis, our dimensionality estimation method suggested using 2 cross-species gradients. The resulting eigenvectors describe the principal gradients of connectivity variation within this shared space. To display the cross-species gradients on the human surface, each human vertex was assigned the gradient value of the centroid of its cluster. This framework allows for a quantitative comparison of how these gradients are represented in each species, revealing both shared and divergent organisational principles.

### Statistical Comparison of Gradients

To test for differences in how each gradient is represented, we ran non-parametric permutation tests on the mean gradient values. We compared the two hemispheres within each species (e.g., Human Left vs. Human Right) and the two species within each hemisphere (e.g., Human Left vs. Chimpanzee Left). In the cross-species comparisons, the human samples were the k centroid values of each hemisphere and the chimpanzee samples the vertex values. For each comparison, we computed the difference between the two group means (first minus second group, e.g., left minus right), built a null distribution by shuffling the group labels 10,000 times, and took as the p-value the proportion of permutations with an absolute difference at least as large as the observed one. Because both samples come from the same eigenvector, the test is unaffected by the arbitrary scale and sign of the eigenvectors. We used alpha = 0.01, report uncorrected p-values for the 13 tests and note where a result does not survive a Bonferroni correction across them (alpha = 0.01/13). We report Cohen’s d as the effect size for every test.

Each generalized Laplacian eigenvector has a degree-weighted mean of zero across all profiles in the embedding. Because the two species contribute equal numbers of profiles, a positive chimpanzee mean on a cross-species gradient largely implies a negative human mean, so the species tests describe how far apart the two species lie along a gradient rather than whether either departs from zero. Label shuffling also treats neighboring vertices as independent, so we repeated all 13 tests on the mean gradient values of 50 and of 100 spatially contiguous parcels per hemisphere, obtained by k-means clustering of the inflated surface coordinates of each temporal lobe mask. Finally, to test whether the human distribution along cross-species G1 was compressed, we compared the standard deviation of the human centroid values with that of the chimpanzee vertex values using the same permutation scheme. We also compared the interquartile ranges, and the standard deviations of the vertex values after excluding vertices that share a surface triangle with a vertex outside the mask. All test results are listed in Supplementary Table S1.

We measured the spatial correspondence between single-species and cross-species gradients with Pearson correlations across vertices. The correlation between human G3 and the human part of cross-species G2 was tested against 500 variogram-matched surrogate maps per hemisphere, generated from geodesic distances on the inflated surface (BrainSMASH; Burt et al., 2020).

To characterize the joint embedding further, we regressed the human part of cross-species G2 on human G1 to G3 across vertices, and fitted cross-species G2 as a quadratic function of G1 for each species and hemisphere. In both cases we report the variance explained (R², ordinary least squares). We also counted the edges of the cross-species nearest-neighbour graph that link a human and a chimpanzee profile, and those that link the two hemispheres within each species. For every profile, we then found its most similar profile (highest η²) in each species and hemisphere and compared the medians of these best-match values between groups. To compare the composition of the profiles along cross-species G1, we computed the Shannon entropy of each vertex profile across the 20 tracts, divided by its maximum (log 20), and the η² between the mean profiles of the top and bottom 10% of G1 values in each species and hemisphere (human centroids and chimpanzee vertices), with all tracts and after removing the arcuate fascicle and renormalising the profiles. We also computed the mean share of each tract in each fifth of the G1 values. The three locations in Figure 4c were chosen by rule: the human centroid with the lowest cross-species G2 value (shown at the member vertex closest to the centroid profile), the chimpanzee vertex with the lowest G2, which is also the chimpanzee vertex closest to that centroid in the space of the first two gradients, and the chimpanzee vertex with the highest G2.

### Data Availability Statement

In line with open science principles, all data and code are made available. Raw human data was obtained from the Human Connectome Project (www.humanconnectome.org), and raw chimpanzee data can be found at chimpanzeebrain.org. The analysis pipeline was implemented using custom Python scripts and standard libraries, including FSL (fsl.fmrib.ox.ac.uk). The full analysis code is available in our public GitHub repository: https://github.com/gfreches/cross-species-conngrads. The repository also contains the temporal lobe masks and the group-average connectivity blueprints of both species, from which the scripts compute the gradients, and the gradients and k-means clustering used in this paper. To facilitate exploration of our results, an interactive visualization of the joint embedding space is accessible online at https://cross-species-gradients.duckdns.org/ and can be run locally from the repository. From the stored gradients, scripts 5 and 6 in the repository reproduce every statistic, including every p-value, and every figure of this paper.

### Generative AI Statement

Gemini 2.5 (Google), ChatGPT 4.5/5 (OpenAI) and Claude 4/5 (Anthropic) were used to generate, adjust, document and check the code in the GitHub repository. The authors carefully reviewed any suggestions made by these models and only included code that was deemed to be technically accurate. After using these tools, the authors reviewed and edited the code as needed and take full responsibility for the content of the published article.

## Results

### Single species gradients: Chimpanzee

To investigate the organizational principles of the temporal lobe in humans and chimpanzees, we first derived connectivity gradients for each species separately. This allowed us to establish the primary axes of connectivity within each species before directly comparing them in a shared cross-species space.

We first determined the ideal number of gradients for each species, which gave two gradients for the chimpanzee and three for the human (reconstruction scores: chimpanzee r = 0.71 for two and 0.80 for three gradients; human r = 0.67 for three and 0.69 for four gradients; Figure 1a, b). For completion, additional gradients are displayed in the Supplementary Material (Supplementary Figures S1 and S2).

**Figure 1.**
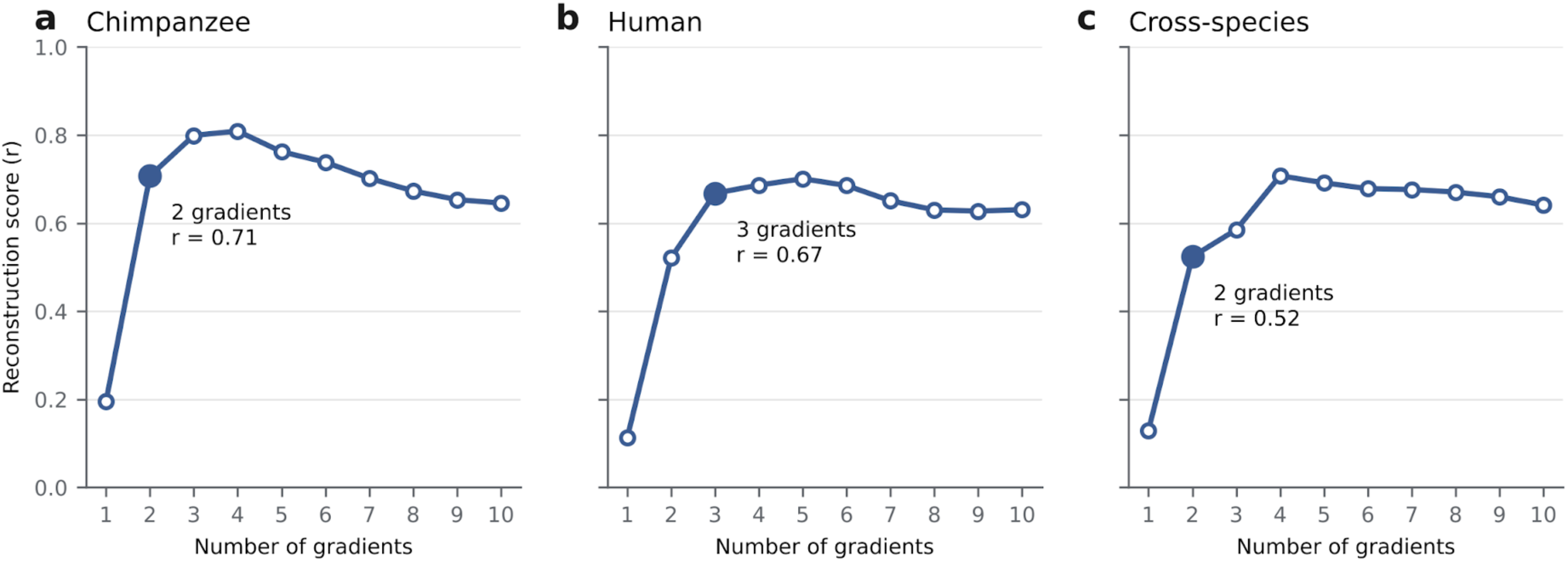
Reconstruction score for 1 to 10 gradients. The dimensionality estimation selects two gradients for the chimpanzee, three for the human and two for the cross-species embedding. The ‘elbow’ in each plot, at two dimensions for the chimpanzee (a), three for the human (b) and two for the cross-species embedding (c), indicates the point of diminishing returns for adding further dimensions, justifying our choice for subsequent analyses.

Figure 2 shows the first two gradients resulting from the Laplacian eigenmap decomposition of the chimpanzee temporal lobe connectivity blueprints. The first gradient runs in a superior to inferior direction, suggesting the main organizational mode of the chimpanzee temporal lobe is determined by the tracts that run longitudinally in this brain region, thus making the direction of greatest variation of blueprints a dorsal-ventral one. This replicates the first gradient found in the human temporal lobe in earlier studies (Blazquez Freches et al., 2020; Vos de Wael et al., 2021) and suggests a shared principle of connectivity across species. The second gradient is centered on the ventral temporal cortex, with what appears to be a hotspot concentrated around the terminations of the inferior longitudinal fascicle.

**Figure 2.**
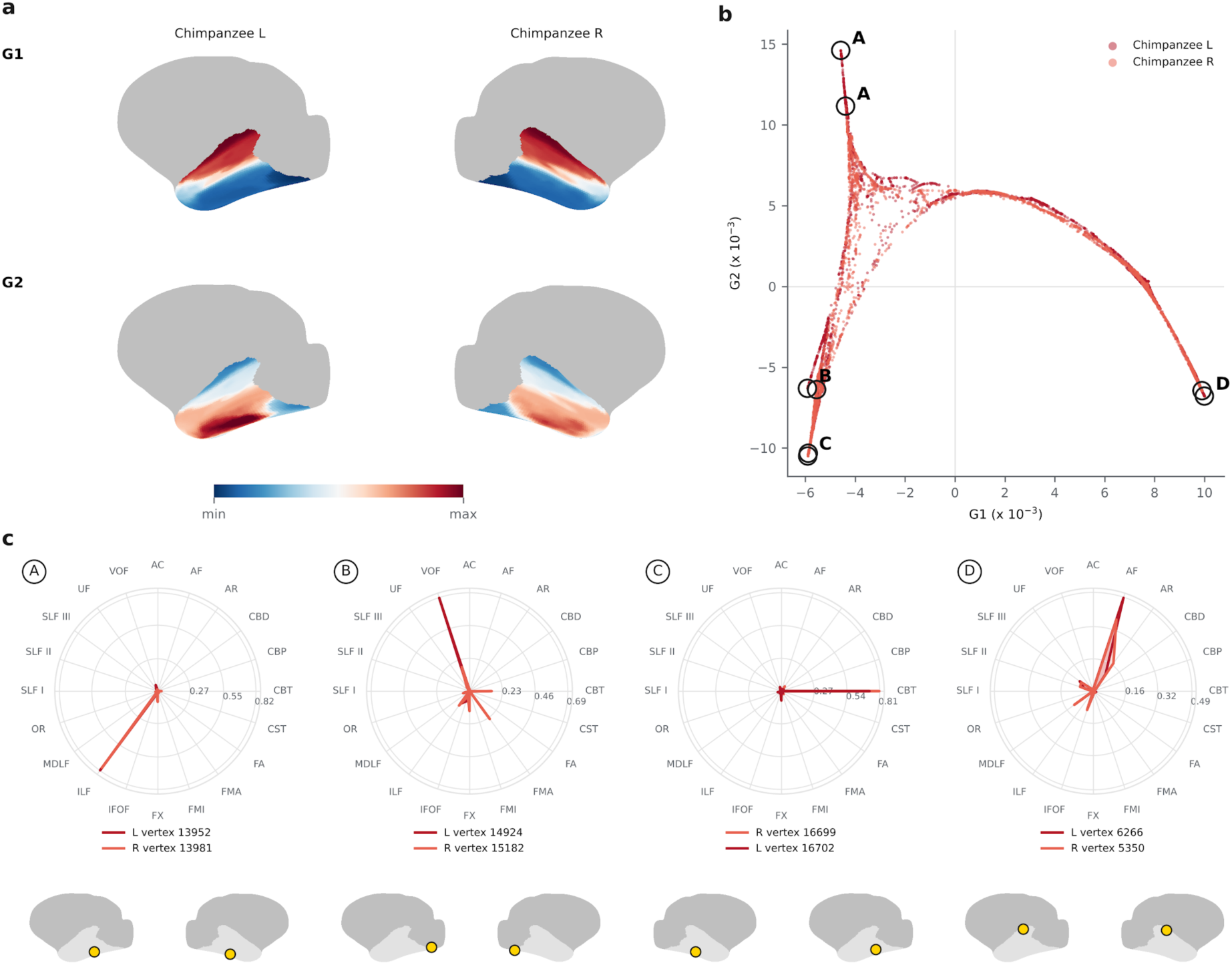
Top 2 eigenvectors resulting from Laplacian eigenmaps for the chimpanzee temporal lobe blueprint data. a, Gradients projected onto the inflated surface, with the first gradient (G1) representing the dominant dorsal-ventral mode of organization and the second gradient (G2) representing a mode centered on ventral termination points. Each row of surface maps shares one color scale (1st to 99th percentile across both hemispheres). b, All vertices of chimpanzee left and right hemisphere projected into a 2D gradient space with representative locations indicated by capital letters corresponding to the connectivity fingerprints presented in c. Circles mark the left- and right-hemisphere vertex of each location. c, Chimpanzee connectivity profiles with all the main white matter bundles at the selected locations (yellow markers show the location on the brain; the left and right hemisphere vertices of each location are overlaid). Tract abbreviations correspond to those indicated in the section Methods –Blueprint creation.

These visual observations can be assessed more formally by displaying the two gradients in a 2D space and investigating the fingerprints of vertices at different locations of the gradients (Figure 2b) and investigating the connectivity profiles with the major white matter tracts of representative locations (Figure 2c). Locations A and D illustrate the extremes of the dorsal-ventral first gradient. The connectivity profile of the vertex at location D, located dorsally in brain space, is driven predominantly by the acoustic radiations and superior temporal terminations of the arcuate fascicle, whereas that of location A, located more ventrally in brain space, is driven by the inferior longitudinal fascicle. Location A is also at one extreme end of the second gradient. Location B at the other extreme is located more posteriorly in brain space. The inferior longitudinal fascicle is still present in the connectivity fingerprint, but so is the more posterior visual vertical occipital fascicle (VOF). In one hemisphere, we can already see the presence of the more medially running cingulum bundle, which is more clearly visible in the connectivity profile of the more medial location C.

The range of the gradients in the two hemispheres is similar for the first gradients, which is reflected in the similar connectivity profiles of the analogous vertices in the two hemispheres, but the range across the second gradient differs across the hemispheres. This was formally assessed using a permutation analysis comparing, for each of the computed gradients, the average gradient values per hemisphere. We found no difference between the left and right hemisphere for the first gradient, but a statistical difference between the hemispheres for the second gradient (G1: difference = −0.0002, p = 0.29; G2: difference = 0.0010, p < 0.0001; Supplementary Figure S3). The G2 asymmetry was small (Cohen’s d = 0.17) and was not significant when the test was repeated on spatially contiguous parcels (p = 0.33 with 50 and p = 0.21 with 100 parcels).

### Single species gradients: Human

Laplacian eigenmapping of the human data was performed in a manner analogous to the chimpanzee analysis above. Adding a third gradient raised the reconstruction score by 0.15 in the human, against 0.09 in the chimpanzee, so the dimensionality rule kept three gradients in the human (Figure 1b). Figure 3a shows the first three gradients. Gradient 1 and Gradient 2 are similar to those found in the chimpanzee, suggesting common modes of organization. Gradient 3 shows a connectivity gradient radiating from the posterior middle temporal gyrus (pMTG) outwards. This gradient has no counterpart among the chimpanzee gradients up to G10 (Supplementary Figure S2), but does conform to a dominant gradient seen in earlier studies focused on the human temporal lobe (Blazquez Freches et al., 2020; Vos de Wael et al., 2021). This seems to suggest a human-unique layout of the connectivity in this region of the brain.

**Figure 3.**
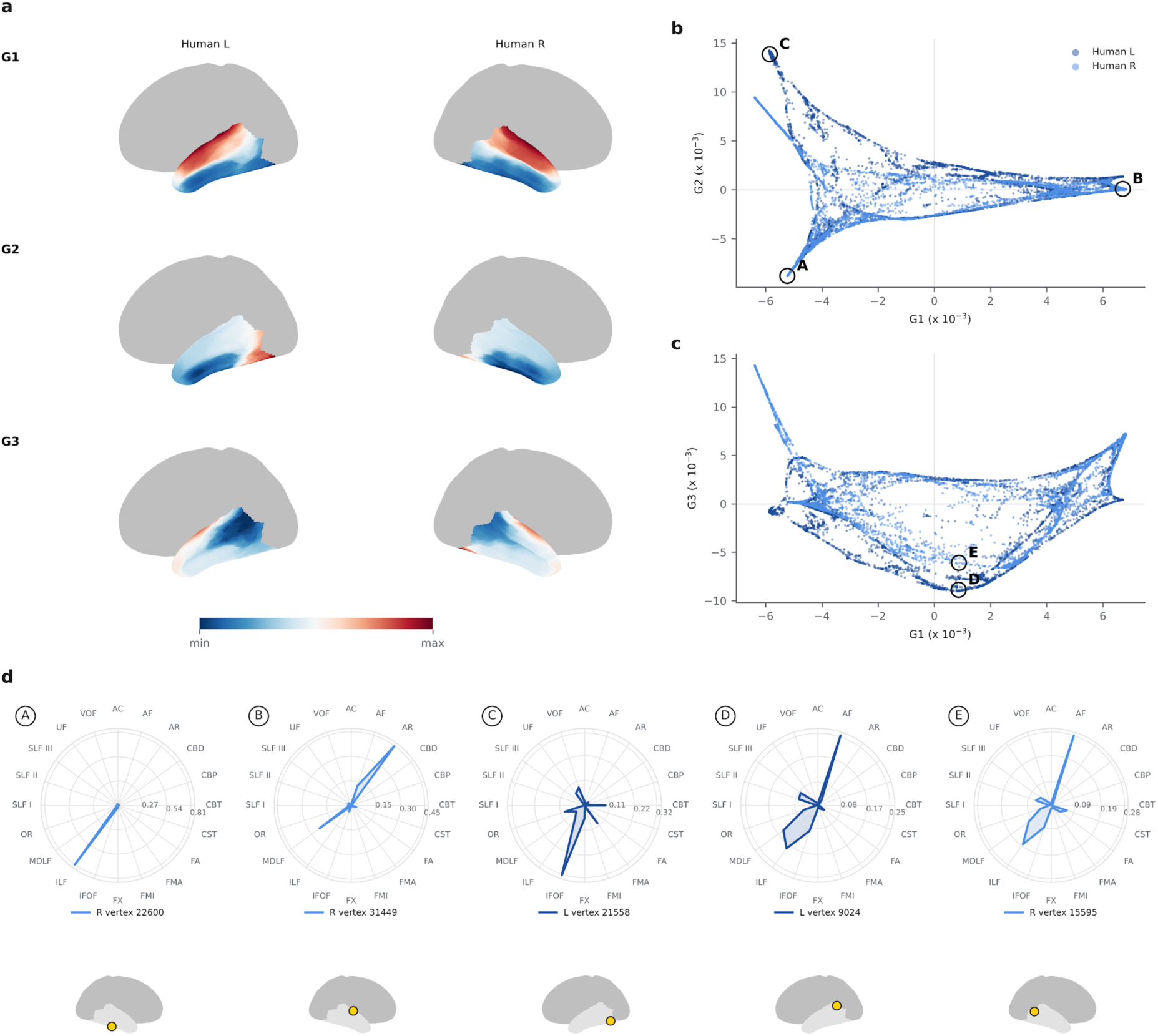
Top three eigenvectors resulting from Laplacian eigenmaps for the human temporal lobe blueprint data. a, Gradients projected onto the inflated surface, with the first gradient (G1) representing the dominant dorsal-ventral mode of organization, the second gradient (G2) representing a mode centered on ventral termination points, and the third gradient (G3) representing a mode centered on the pMTG. Surface maps share one color scale per row, as in Figure 2. b, c, All vertices of human left and right hemisphere projected into a 2D gradient space for the first and second gradients (b) and first and third gradients (c) with representative locations indicated by capital letters corresponding to the connectivity fingerprints presented in d. d, Human connectivity profiles with all the main white matter bundles at the selected locations (yellow markers show the location on the brain). Tract abbreviations correspond to those indicated in the section Methods –Blueprint creation.

We can again display the gradients in a 2D space (Figure 3b, c) and investigate the fingerprints of vertices at different locations of the gradients (Figure 3d). This shows that the distributions of human Gradients 1 and 2 were strikingly similar to those of the chimpanzee, again suggesting a common mode of connectivity across the two species. At the extreme ends of the first gradient, ventral location A showed predominant connectivity with the visual ILF, while the dorsal location B showed predominant connectivity with the acoustic radiation. At the extreme ends of the second gradient, both locations A and C showed innervation by visual tracts, with ILF and IFOF dominating, respectively. The extreme end of the third gradient, at location D in the pMTG of the left hemisphere and location E of the right hemisphere, was dominated by the arcuate fascicle with additional strong innervation of the ILF.

We compared the human gradients across hemispheres using a permutation analysis similar to the chimpanzee analysis (Supplementary Figure S4). We found that Gradient 1 was bilaterally symmetric, showing no significant difference between the hemispheres (difference = −0.0001, p = 0.41). In contrast, both Gradients 2 and 3 were significantly lateralized (G2: difference = 0.0015; G3: difference = −0.0019; both p < 0.0001). This pattern suggests that while the fundamental superior-inferior organization (Gradient 1) is conserved across both hemispheres, the organizational principles captured by Gradient 2 and Gradient 3 exhibit lateralization patterns. The G3 asymmetry was the largest within-species effect (Cohen’s d = −0.46) and remained significant at the parcel level (p = 0.008 with 50 and p = 0.0004 with 100 parcels). The G2 asymmetry (d = 0.35) was borderline at the parcel level (p = 0.050 and p = 0.0096).

### Cross-species gradients

Having established the organizational principles within each species, which yielded both shared gradients and a potentially human-specific, lateralized Gradient 3, we proceeded by combining both species’ connectivity data into a common embedding space in order to derive cross-species gradients.

To ensure this analysis was not biased, we first used an asymmetric K-Means clustering approach to downsample the human data to match the dimensionality of the chimpanzee data. The resulting human "centroid" profiles were then concatenated with the original, full-resolution chimpanzee vertex profiles. Before proceeding with Laplacian eigenmapping, we had to confirm that this downsampling did not distort the intrinsic similarity structure of the human data. To do this, we correlated the pairwise similarity matrix from the original, high-resolution blueprint with the similarity matrix from the new, centroid-based blueprint. The resulting correlation (r = 0.9999 in both hemispheres; Supplementary Figure S5) confirmed that the downsampling procedure preserved the data’s topological structure, validating the use of this combined matrix.

With this validation complete, we applied the Laplacian eigenmapping pipeline to the combined matrix. A data-driven dimensionality estimation, identical to that used for the single-species analysis, revealed that two cross-species gradients were optimal for capturing the shared organizational structure (reconstruction score r = 0.52 for two and 0.59 for three gradients).

Having established and validated this shared two-dimensional framework, we next projected the vertices from both species into this common space to directly compare their organizational patterns. We concentrate here on the first two gradients, as addition of a third gradient did not greatly increase the reconstruction score (Figure 1c), although for completeness all gradients are displayed in the supplementary material. Cross-species G3 and G4 are shown in Supplementary Figures S6 and S7. G4 closely reproduced the second chimpanzee gradient (r = 0.95 left, 0.94 right).

The principal gradient (Gradient 1) from this shared analysis follows a clear superior-to-inferior axis in both species, separating the superior temporal gyrus from the inferior temporal regions (Figure 4a). What is also clear is that both top and bottom extremes of the common gradient are dominated by chimpanzee vertices. This finding provides direct evidence for a shared, homologous organizational axis in the primate temporal lobe. It also, however, points to a reorganization of this principle in the human brain, which occupies a more compressed range along the G1 axis. This is also evident when plotting all human and chimpanzee vertices in a two-dimensional space (Figure 4b). The standard deviation of the human values along G1 was 56% (left) and 59% (right) of that of the chimpanzee values (permutation p < 0.0001 in both hemispheres; Supplementary Figure S8). This compression is not a by-product of the downsampling, as the k-means centroids retained 99.97% of the variance of the human connectivity profiles. It was also not confined to the tails of the distribution or to the edges of the masks: the interquartile range of the human values was 56% (left) and 57% (right) of that of the chimpanzee values, and the standard deviation ratio was 56% and 60% when vertices on the mask boundary were excluded. The topography of cross-species G1 was nonetheless almost identical to that of the first single-species gradient of each species (r = 0.99 in both human hemispheres and r = 1.00 in both chimpanzee hemispheres).

**Figure 4.**
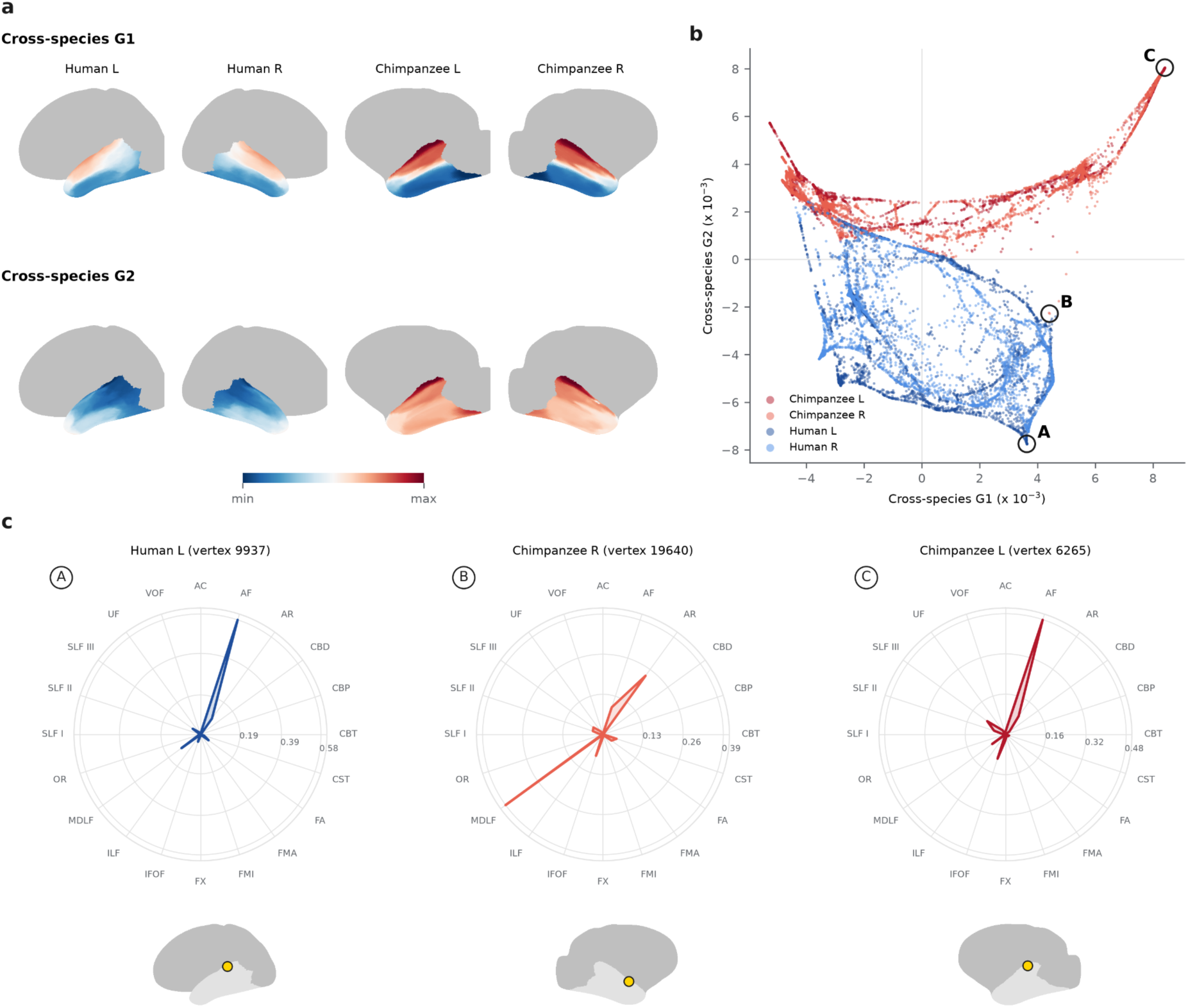
Top two eigenvectors resulting from Laplacian eigenmaps for the joint human and chimpanzee temporal lobe blueprint data. a, Gradients projected onto the inflated surface, with the first gradient (G1) representing the dominant dorsal-ventral mode of organization and the second gradient (G2) representing a mode centered on posterior MTG. b, All vertices of human and chimpanzee left and right hemisphere projected into a 2D gradient space with representative locations indicated by capital letters corresponding to the connectivity fingerprints presented in c. c, Connectivity profiles at the selected locations (yellow markers show the location on the brain). The human vertex at the lowest end of the second gradient (A) shows an almost exclusive arcuate fascicle (AF) dominance, which is not the case for the chimpanzee vertex closest to it in the gradient space (B). The chimpanzee vertex at the highest end of the second gradient (C) lies at the dorsal end of the first gradient and is also dominated by the AF. Tract abbreviations correspond to those indicated in the section Methods –Blueprint creation.

The narrower human range was already present in the connectivity profiles. Human vertex profiles had a higher normalised entropy across the 20 tracts than chimpanzee profiles (0.67 against 0.58 in the left hemisphere and 0.64 against 0.59 in the right), so each human vertex drew on a broader mix of tracts. The mean profiles of the dorsal and ventral ends of G1 (the top and bottom 10% of values) were accordingly more similar in the human (η² = 0.45 left, 0.44 right) than in the chimpanzee (0.36 and 0.37). The arcuate fascicle shows how the composition differs: in the chimpanzee it contributed only in the dorsal fifth of G1 (mean share 0.11 left and 0.10 right, below 0.01 in the other fifths), whereas in the human it was present from the middle fifth onward (0.08 to 0.18). Removing the arcuate fascicle from the profiles did not remove the difference between the ends (η² = 0.46 and 0.45 in the human, 0.38 and 0.39 in the chimpanzee), so the narrower range does not depend on this tract alone.

In contrast to the conserved first gradient, the second cross-species gradient (G2) captures clear species-specific features. There is an almost clean separation between the species. In Figure 4a, the chimpanzee temporal lobe is dominated by the positive end of the gradient (reddish colors), corresponding to the superior and inferior extremes previously seen in the first gradient. Conversely, the human temporal lobe is defined by the negative end of the gradient (blueish colors). In the human, the negative end of this gradient is centered on the posterior middle temporal gyrus (pMTG) and shows a visible asymmetry, with a wider representation on the human left hemisphere. In the two-dimensional representation of all vertices (Figure 4b) it can also be seen that the lower values of the second gradient are dominated by human vertices. This gradient, therefore, highlights a primary axis of divergence in temporal lobe organization between the two species.

The connectivity features driving this unique human organization are demonstrated by the connectivity profiles. At the most extreme end of the unique gradient in the human, the connectivity profile is dominated by the arcuate fasciculus (Figure 4c, location A). This vertex is located on the dorsal part of the posterior MTG. The chimpanzee vertex closest to it in the gradient space is located more anteriorly on the dorsal MTG and shows a connectivity profile with very little arcuate fascicle contribution (Figure 4c, location B). The most extreme chimpanzee vertex on the second gradient lies on the dorsal edge of the temporal lobe, at the dorsal end of G1, and its profile is also dominated by the arcuate fascicle, with weaker contributions from the inferior fronto-occipital fascicle, the third branch of the superior longitudinal fascicle and the acoustic radiation (Figure 4c, location C). Its position at the top of G2 follows from its position at the end of G1, as expected from the arc described below, rather than from a profile unlike that of the human end.

This finding directly synthesizes the results from our single-species analysis. While the first gradient in the cross-species space replicates the first gradient from both individual species, the second cross-species gradient puts chimpanzee and human-specific vertices on opposite points of the spectrum. In the human, the features of this second cross-species gradient partly correspond to the human-only third gradient, including its centering on the posterior MTG, its connectivity profile dominated by the arcuate fascicle, and its lateralization. Across human vertices, cross-species G2 correlated with human G3 (r = 0.55 left, 0.27 right; neither exceeded a variogram-matched spatial null, p = 0.17 and p = 0.56) and with human G2 (r = −0.50 left, −0.49 right). The three human gradients together explained 77% (left) and 69% (right) of its variance, so the human part of cross-species G2 combines features of all three human gradients rather than reproducing G3 alone, and its correspondence with G3 is stronger in the left hemisphere. For the chimpanzee, the second cross-species gradient is high at both ends of the first gradient and lowest in between, so that chimpanzee vertices trace a U-shaped arc in the scatter plot (Figure 4b). Spectral embeddings often produce this shape when the second eigenvector partly repeats the first at a higher frequency, so we do not interpret the chimpanzee end of the gradient as a separate organizational feature. A quadratic function of G1 explained 90% (left) and 91% (right) of the variance of the chimpanzee G2 values, against 18% and 32% for the human values. The species difference lies in the human vertices, which fall almost entirely below the chimpanzee arc across the whole range of the first gradient.

To formally test the apparent hemispheric asymmetry within the shared cross-species space, we applied the same non-parametric permutation test used in the single-species analyses above to the mean gradient values for each hemisphere (Supplementary Figure S9). The results confirm that the conserved first gradient is not lateralized in either species (human: difference = 0.0001, p = 0.032; chimpanzee: difference = −0.0002, p = 0.19). In contrast, the organizational principle captured by the second gradient is significantly lateralized in *both* species (human: difference = −0.0004; chimpanzee: difference = 0.0002; both p < 0.0001), though as shown on the surface maps and the scatter plot (Figure 4a, b), the anatomical nature of this lateralization is fundamentally divergent. Both G2 asymmetries were small (Cohen’s d = −0.17 in the human and 0.14 in the chimpanzee), and neither remained significant when the test was repeated on spatially contiguous parcels (human p = 0.30 and 0.15, chimpanzee p = 0.41 and 0.29, with 50 and 100 parcels).

Having tested for asymmetry, we next provide a direct statistical test of the species divergence visible in Figure 4. We conducted permutation tests comparing the mean gradient values between the species for each hemisphere (Supplementary Figure S10). G1 showed a small difference between species in the left hemisphere (difference = 0.0003, p = 0.0016, not significant after Bonferroni correction) but not in the right (difference < 0.0001, p = 0.98), while G2 differed in both hemispheres (left: difference = −0.0068; right: difference = −0.0062; both p < 0.0001). The G2 differences were large (Cohen’s d = −3.39 left, −3.37 right) and remained significant at the parcel level (p < 0.0001), whereas the G1 differences were negligible (d = 0.08 left, < 0.01 right) and were not significant at the parcel level (p ≥ 0.38). These statistical results support our central findings: a first gradient shared by both species and a second gradient that separates them.

## Discussion

We investigated principles of organization of the temporal lobe of the chimpanzee and the human using a Laplacian eigenmapping approach of white matter connectivity data obtained using diffusion MRI. Across species, we found a similar first gradient of dorsal-ventral organization. This was the dominant gradient in both species, although the cross-species analysis showed this gradient to be more constrained in humans than in chimpanzees. In the human, each temporal lobe vertex connected to a broader mix of tracts than in the chimpanzee. As a result, the dorsal and ventral ends of the gradient differed less in their connectivity, effectively narrowing its range. The tracts that define the gradient also differed: the arcuate fascicle, which in the chimpanzee was restricted to the dorsal end, extended into the middle of the gradient in the human, in line with its extension into the middle temporal gyrus (Rilling et al., 2008). The narrower range remained when we left the arcuate fascicle out. The human data also have a higher angular resolution, which on its own would make the profiles more mixed, so part of this difference may be methodological. In addition to the shared dominant gradient, a gradient centered on the posterior middle temporal gyrus and dominated by the arcuate fascicle was identified in the human and shown in the cross-species analysis to be almost exclusively present in this species. This component was lateralized toward the left hemisphere, consistent with the lateralization of the arcuate fascicle (Eichert et al., 2019).

In this study, we have used Laplacian eigenmapping to investigate connectivity gradients as a way to look at principles of organization of a part of the cortex. While there is no doubt that this approach can identify individual brain regions, including by means of connectivity profiles (Mars et al., 2018a), gradients allow one to visualize overarching principles of organization at a larger scale. Importantly, overlapping gradients allow one to visualize multiplicity of organization, where local patches of cortex are part of more than one organizational principle (Haak and Beckmann, 2020). This approach rose to prominence following a study by Margulies and colleagues (2016), arguing cortex-wide gradients from primary to association cortex overlap with modality-specific organization. Subsequent work showed these gradients were present across modalities (Huntenburg et al., 2018), and similar approaches have been used in model species, including the mouse (Huntenburg et al., 2020). Joint embeddings have also been used to compare species, but only for the human and the macaque and for the cortex as a whole (Xu et al., 2020). Here we focus on the temporal lobe and compare the human with its closest living relative, the chimpanzee.

To our knowledge, this is the first gradient analysis of temporal lobe connectivity in the chimpanzee. Early studies have investigated particular white matter tract systems in the chimpanzee, including the arcuate fascicle (Rilling et al., 2008), the superior longitudinal fascicles (Hecht et al., 2015), and temporal longitudinal fibers (Bryant et al., 2019; Roumazeilles et al., 2020). Roumazeilles and colleagues (2020) compared temporal lobe organization across humans and non-human primates, including the chimpanzee, and reported an increasing difference between human and non-human primate brain organization if one focuses on association fiber systems compared to limbic fibers. The arcuate was identified as the major source of differences. Sierpowska and colleagues (2022) extended these results, showing how different branches of the arcuate differ between chimpanzees and humans, including the temporal-parietal branch, and a recent study compared the deep white matter of humans and chimpanzees tract by tract (Chauvel et al., 2026). Here, we extend these results further, showing how these differences affect the overall organization of the temporal lobe.

In our approach, the connectivity blueprints already describe the cortex of both species in a joint space of homologous tracts, so the Laplacian mainly reduces the dimensionality of the joint data and shows how the gradients present in it appear in each brain. This also means that the sparse links between the species in the nearest-neighbor graph are themselves evidence of divergence: only 0.75% of the graph’s edges linked a human and a chimpanzee profile, compared with 6 to 9% linking the two hemispheres of the same species. Human profiles also found poorer matches in the chimpanzee than the reverse, most of all in the left hemisphere, in line with studies that compared blueprints directly using KL divergence (Mars et al., 2018b; Roumazeilles et al., 2020). These approaches look at the same question through different lenses and contribute independently: tract-level comparisons show which pathways changed and divergence maps show how dissimilar each location is, whereas the gradients show how the tracts combine into axes of organization across the whole temporal lobe, here one axis conserved across species and one that diverged.

In comparative neuroscience, most statements about differences between brains concern statements about size. This is mostly due to practical considerations, since histological or tracer studies are laborious and require sacrifice of animals. Comparative neuroimaging has the dual advantage that no animal sacrifice is required and different types of tissue information can be acquired at high speed (Mars et al., 2014; Thiebaut de Schotten et al., 2019). This latter advantage means that more sophisticated hypotheses can be tested. While an increase in brain size is commonly interpreted as an increase in computational power, differences in brain organization can also imply different computational abilities (Eichert et al., 2020). The current study exemplifies this, showing how the connectional architecture of the human and chimpanzee temporal lobe differs, which means at the very least that the information available to homologous brain regions is different in the two species. More specifically, our cross-species joint embedding placed the posterior middle temporal gyrus (pMTG) at the human-specific edge of a divergent connectivity gradient, driven by a human-unique signature of tracts in that region. Connectivity-based parcellation of the chimpanzee brain likewise places the largest human-chimpanzee connectivity differences in middle and posterior temporal cortex (Wang et al., 2025). Recently, high-resolution diffusion imaging demonstrated that direct AF projections into the MTG might be present in both wild and captive chimpanzees, although they are much less prominent (Becker et al., 2025). Taken together, these findings suggest that in the human lineage, this pathway did not simply increase in volume. Rather, as captured by our joint embedding, it reorganized the surrounding connectivity landscape, emerging as a lateralized principle of temporal lobe organization. We therefore suggest that the establishment of the AF-pMTG pathway as a principal organizational axis, rather than its sudden appearance in the hominin lineage, represents a key modification to the neural circuitry that ultimately supports human communication systems.

This study has several limitations. The two datasets differ in acquisition: the human data were collected *in vivo* with multi-shell diffusion MRI at 1.25 mm isotropic resolution, whereas the chimpanzee data were collected under anesthesia with a single shell (b = 1000 s/mm^2^) at 1.8 mm resolution. Lower resolution and fewer diffusion directions make it harder for tractography to follow small or sharply curving terminations, so our chimpanzee blueprints may under-represent the arcuate terminations in the chimpanzee middle temporal gyrus that Becker et al. (2025) found with high-resolution post-mortem data. We analyzed group-average blueprints, which do not capture individual variability, and the k-means step averaged human vertices with similar profiles, even though it preserved their similarity structure. The temporal lobe masks were defined differently in the two species, and the 20 tracts limit the gradients to differences these tracts can express.

The identification of the temporal lobe as a hotspot for evolutionary change in the human lineage enables us to move beyond a focus purely on the prefrontal cortex. Interestingly, temporal extensions are found in other big-brained mammals as well, in particular in cetaceans (Berns et al., 2015) and carnivores (Boch et al., 2025). However, these temporal extensions in different mammalian orders are thought to be convergent, rather than homologous (Bryant and Preuss, 2018). In primates, the temporal lobe houses an extensive visual association cortex, which is thought to have been co-opted for processing social information as well (Braunsdorf et al., 2021). Whether a similar specialization is responsible for the cetacean and carnivoran temporal extensions remains a matter for future research. The present study demonstrates a promising approach to tackling this question.

In conclusion, humans and chimpanzees share a dorsal-ventral organization of the temporal lobe, but the human temporal lobe has an additional, lateralized axis of organization centered on the pMTG and dominated by the arcuate fascicle. This axis grew out of a pathway the chimpanzee also has, which supports the view that the human brain became ready for language by reorganizing connections already present in other primates.

## Acknowledgements

GBF was funded by the Language in Interaction Gravitation grant from the Netherlands Organisation for Scientific Research (NWO) [024.001.006]. The work of RBM is supported by the Medical Research Council UK (MRC) [MR/Y010698/1]. KVH gratefully acknowledges funding from the Netherlands Organisation for Scientific Research (NWO) [Vidi 09150171910043]. For the purpose of Open Access, the authors have applied a CC BY public copyright license to any Author Accepted Manuscript version arising from this submission.

## Author contributions

Conceived the study: GBF, CFB, RBM

Provided analysis tools: GBF, KVH

Data analysis: GBF, RBM

Interpretation: GBF, KLB, RBM

Wrote the manuscript: GBF, RBM

Edited the manuscript: KLB, HVH, CFB

Supervision: CFB, RBM

## Supplementary Material

**Figure S1.**
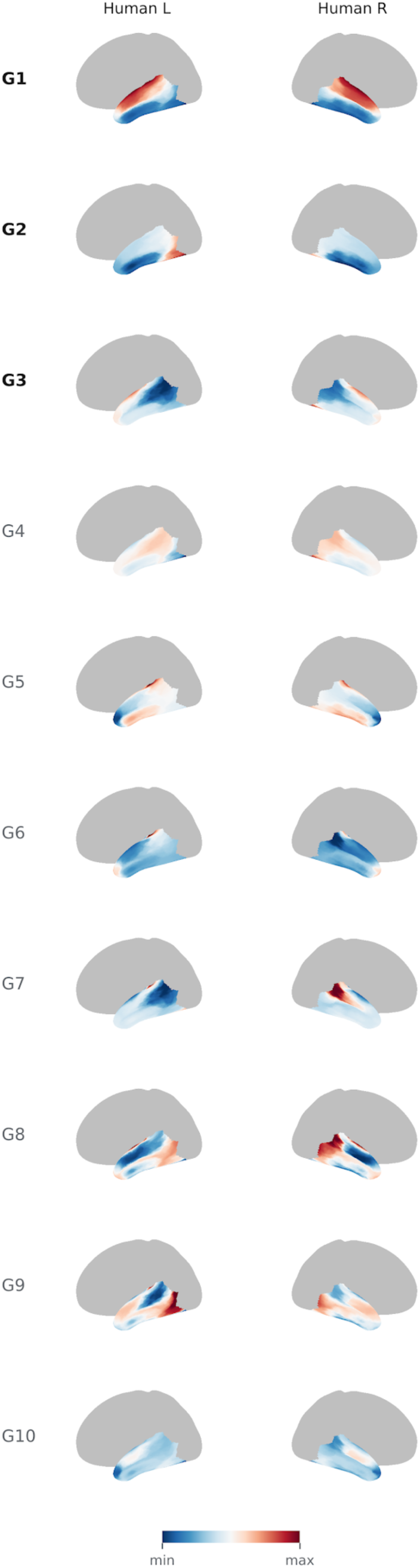
Human single-species gradients G1 to G10 on the inflated left and right temporal lobe (lateral view). Each row has one color scale for both hemispheres (1st to 99th percentile of the values). The three gradients retained by the dimensionality estimation are labeled in bold.

**Figure S2.**
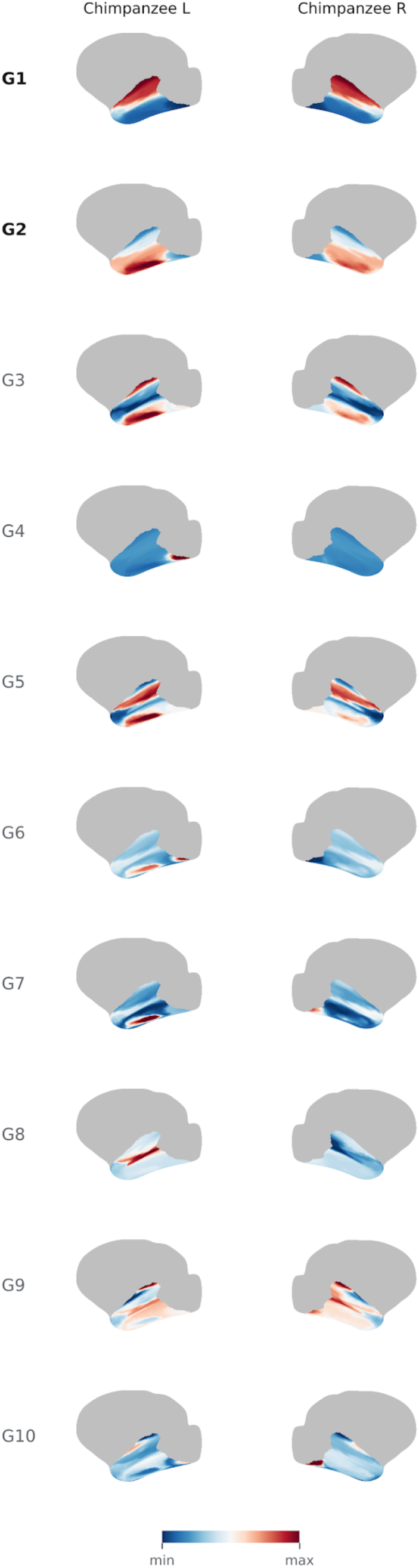
Chimpanzee single-species gradients G1 to G10, shown as in Figure S1. The two retained gradients are labeled in bold.

**Figure S3.**
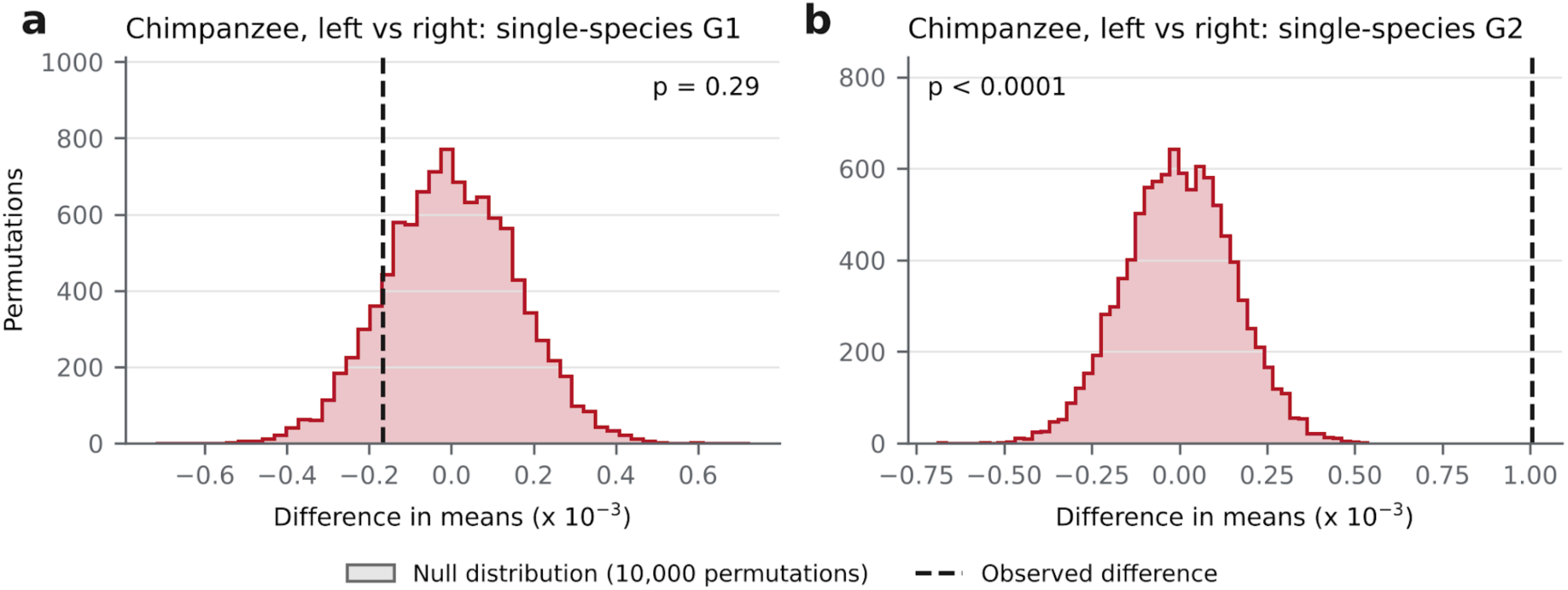
Histograms of the null distribution resulting from the permutation test done between the average gradient values between chimpanzee hemispheres, for the first (a) and second (b) gradients. The shaded histogram shows the null distribution (10,000 permutations), the dashed line shows the observed difference, and each panel gives the p-value.

**Figure S4.**
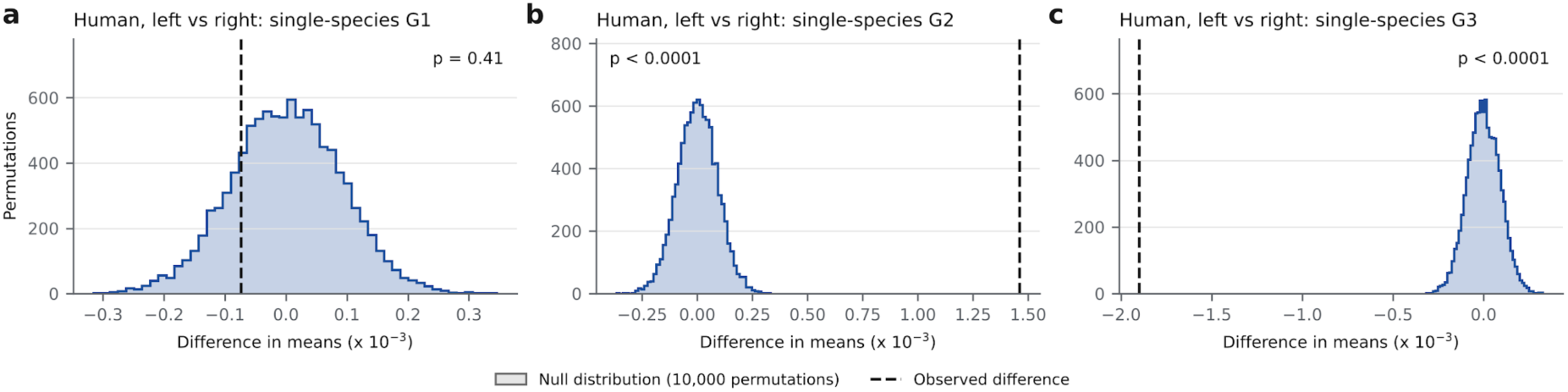
Histograms of the null distribution resulting from the permutation test done between the average gradient values between human hemispheres, for the first (a), second (b), and third (c) gradients. Histograms, lines and p-values as in Figure S3.

**Figure S5.**
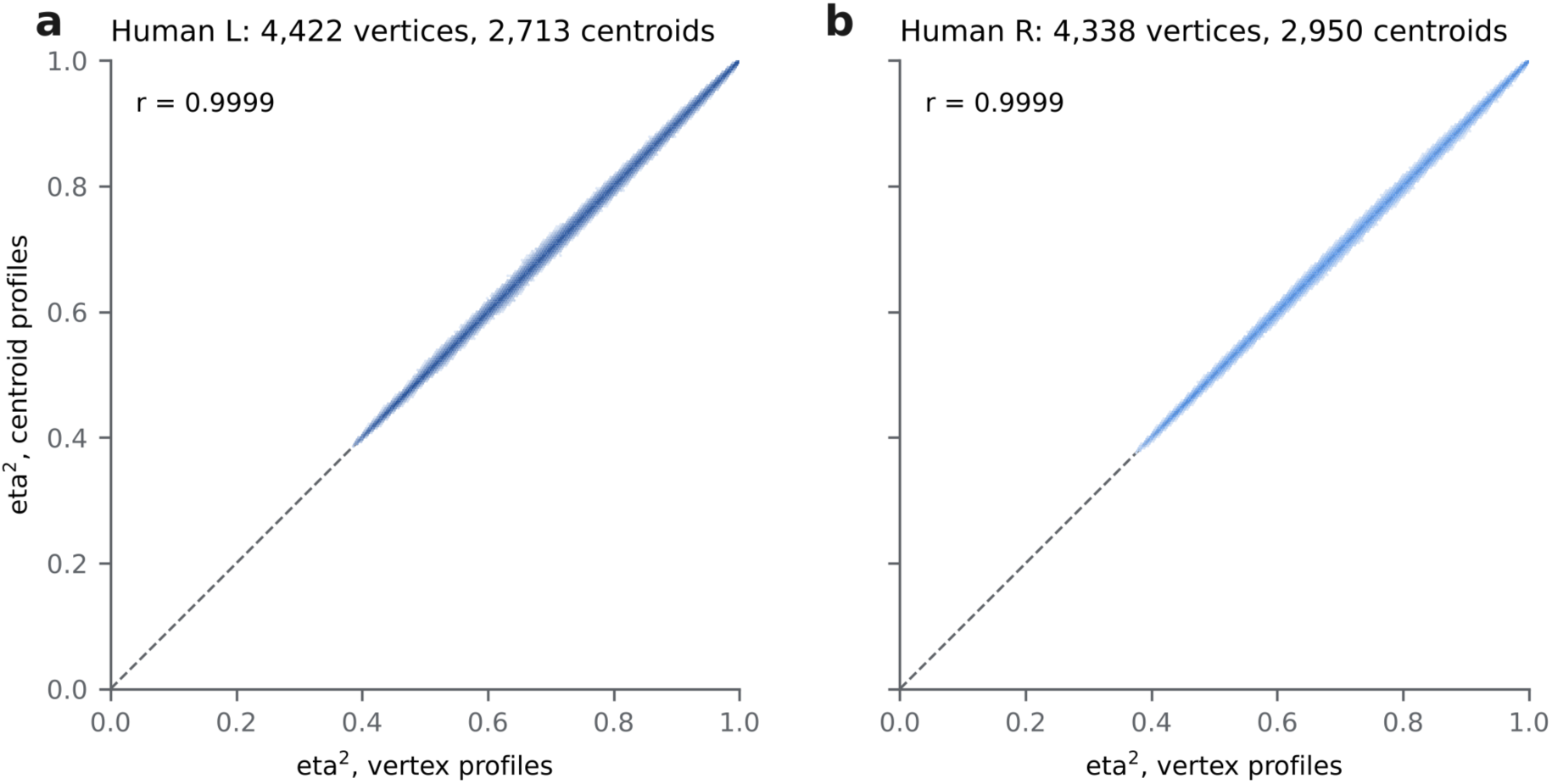
Validation of the K-means downsampling procedure for the left (a) and right (b) human hemispheres. The plots show a near-perfect correlation (Pearson’s r = 0.9999 in both hemispheres) between the pairwise vertex similarities from the original, high-resolution blueprint and the similarities from the downsampled, centroid-based blueprint. This high fidelity confirms that the downsampled data preserves the original topological structure. Each panel shows the density of all vertex pairs (darker is denser), with the identity line dashed.

**Figure S6.**
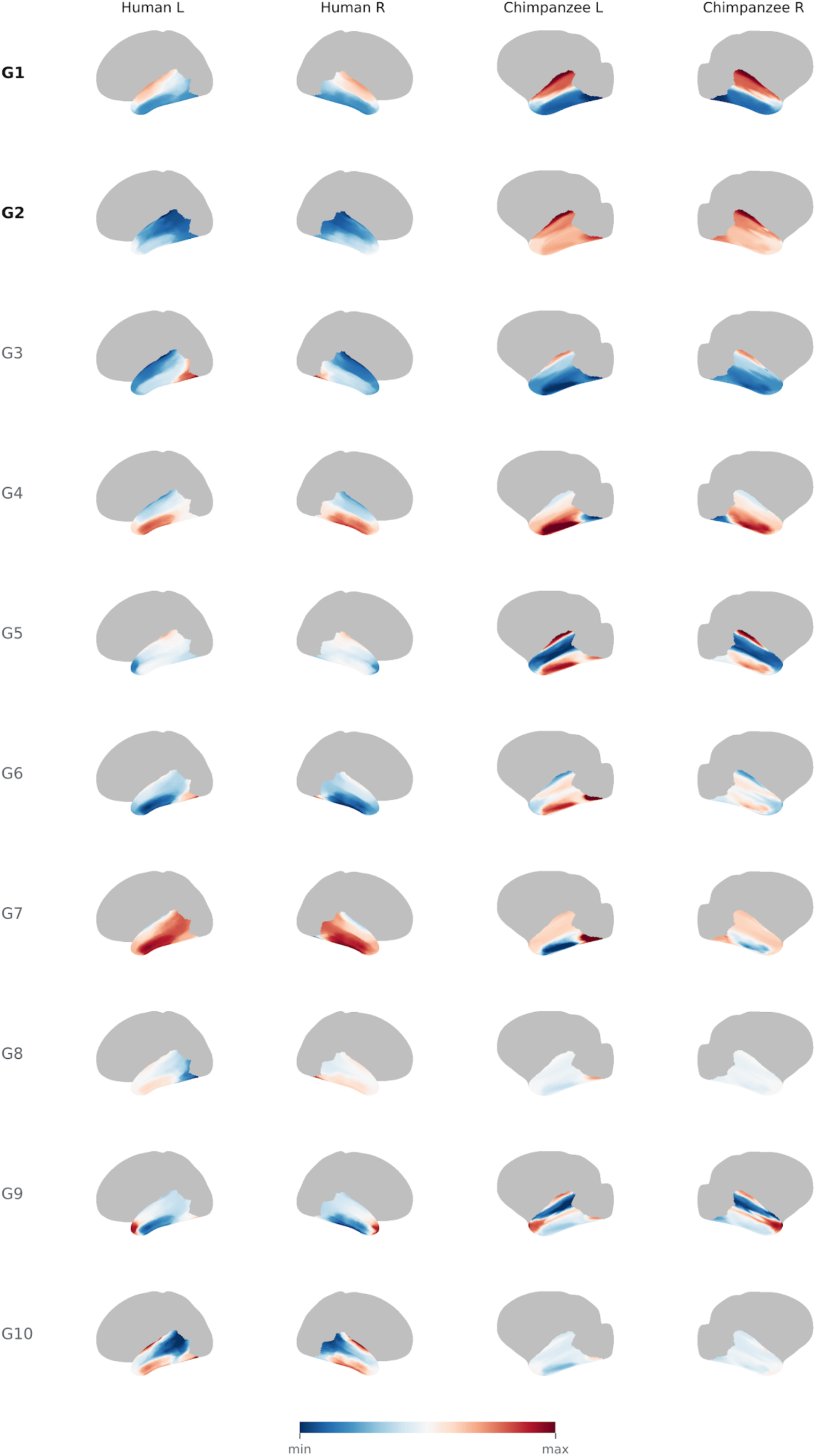
Cross-species gradients G1 to G10 on the human and chimpanzee surfaces. Human vertices take the value of their k-means centroid. Each row has one color scale for both species and both hemispheres, and the two retained gradients are labeled in bold.

**Figure S7.**
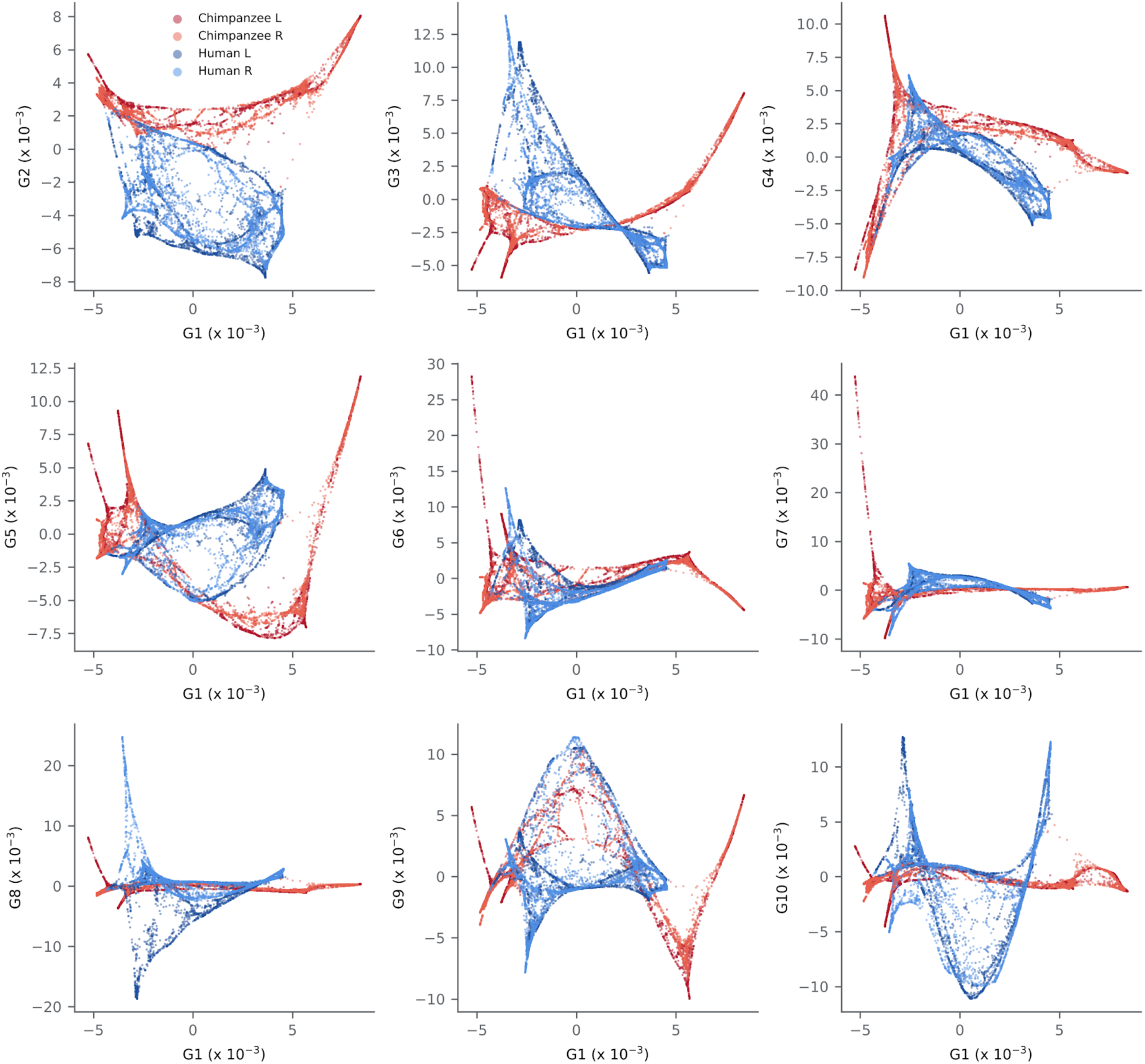
Cross-species G1 against G2 to G10 for all human centroids and chimpanzee vertices. On G2, the chimpanzee values trace a U-shaped arc over G1. G4 closely reproduces the second chimpanzee gradient (r = 0.95 left, 0.94 right).

**Figure S8.**
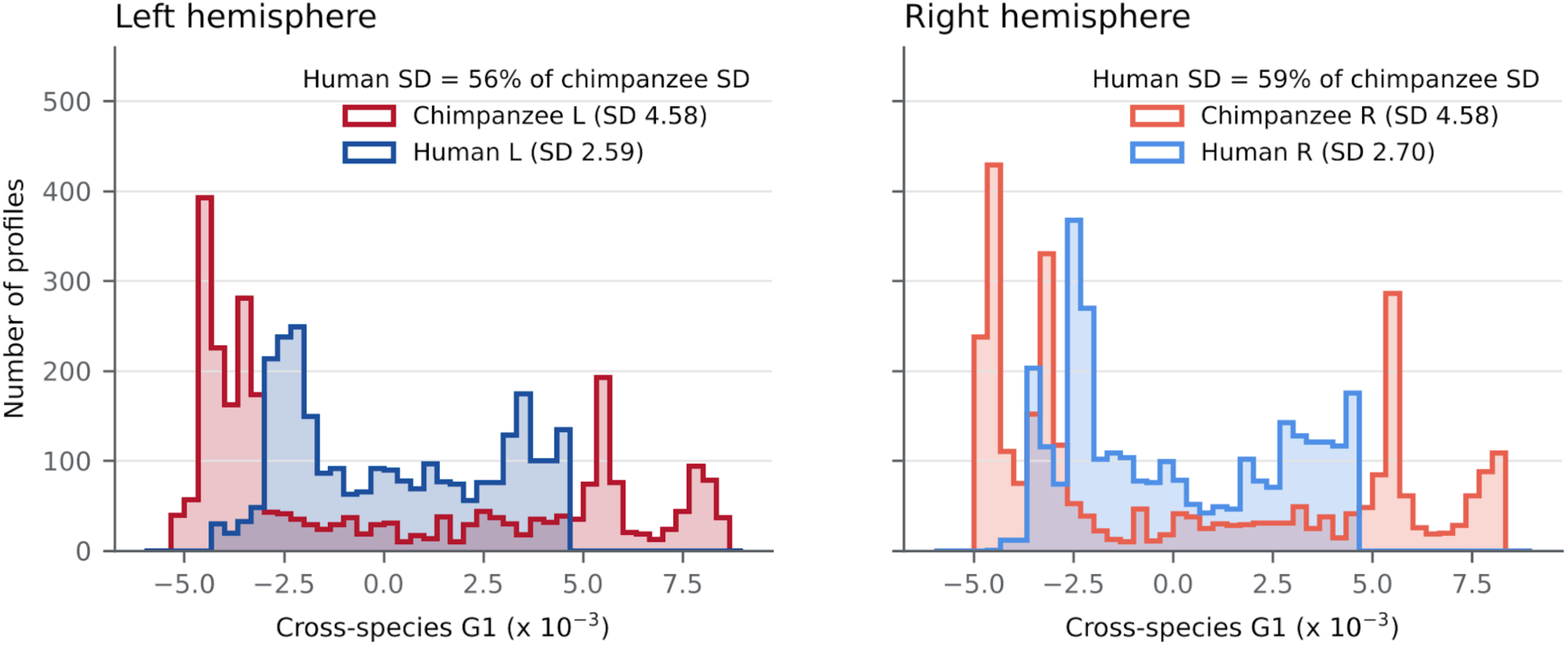
Distribution of the cross-species G1 values of the human centroids and the chimpanzee vertices in each hemisphere. The human standard deviation is 56% (left) and 59% (right) of the chimpanzee standard deviation (permutation test on the difference in standard deviation, 10,000 permutations, p < 0.0001).

**Figure S9.**
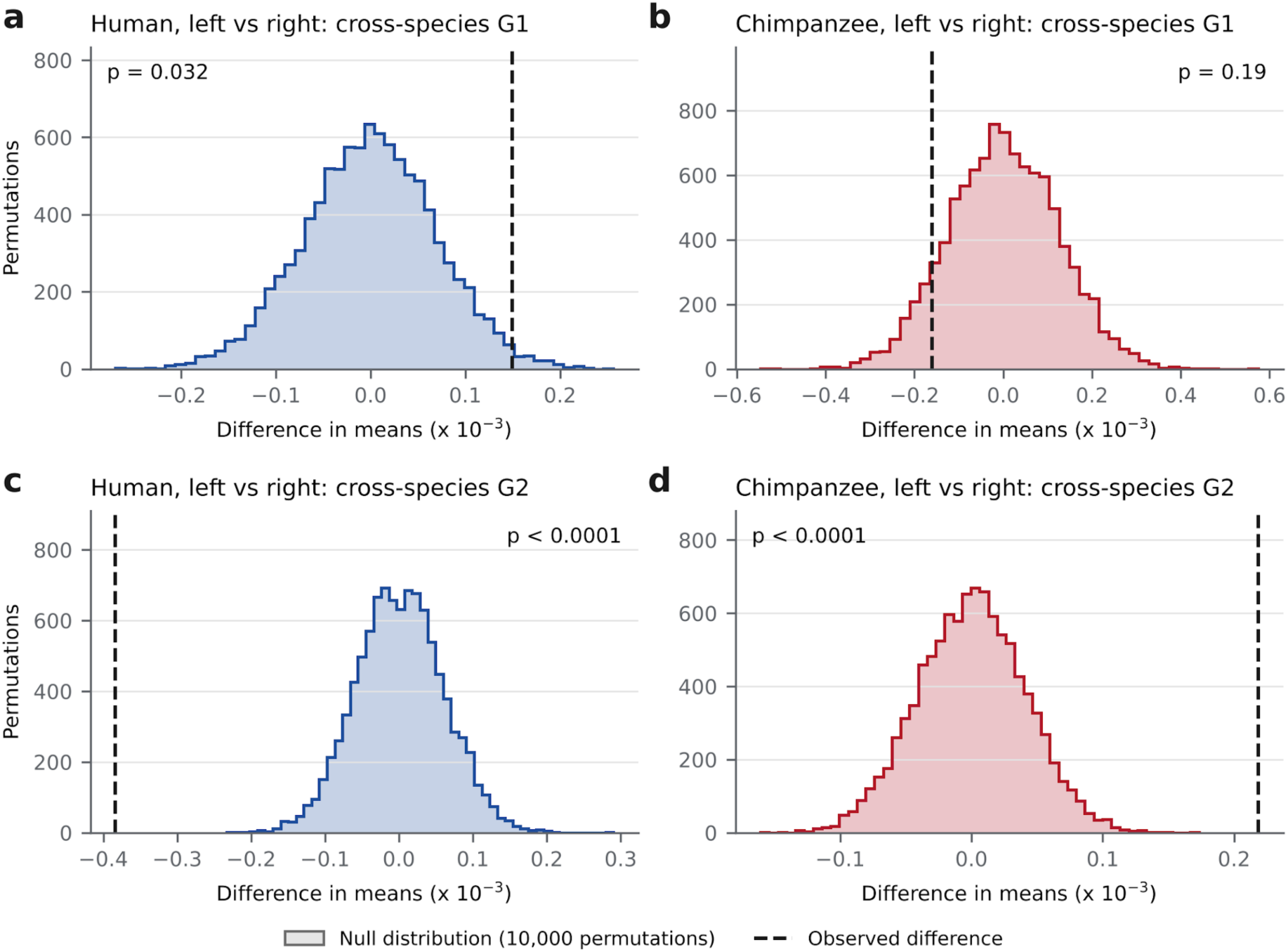
Permutation tests for hemispheric asymmetry (lateralization) in the cross-species space. a, The conserved first cross-species gradient shows no significant difference between the human hemispheres, replicating our single-species finding. b, Similarly, the first gradient is not lateralized in the chimpanzee, also replicating the single-species result. c, The second cross-species gradient differs between the human left and right hemispheres (p < 0.0001), but the effect is small (Cohen’s d = −0.17) and does not hold when the test is repeated on spatial parcels. d, The chimpanzee shows a similarly small difference on this gradient (d = 0.14), which also does not hold at the parcel level.

**Figure S10.**
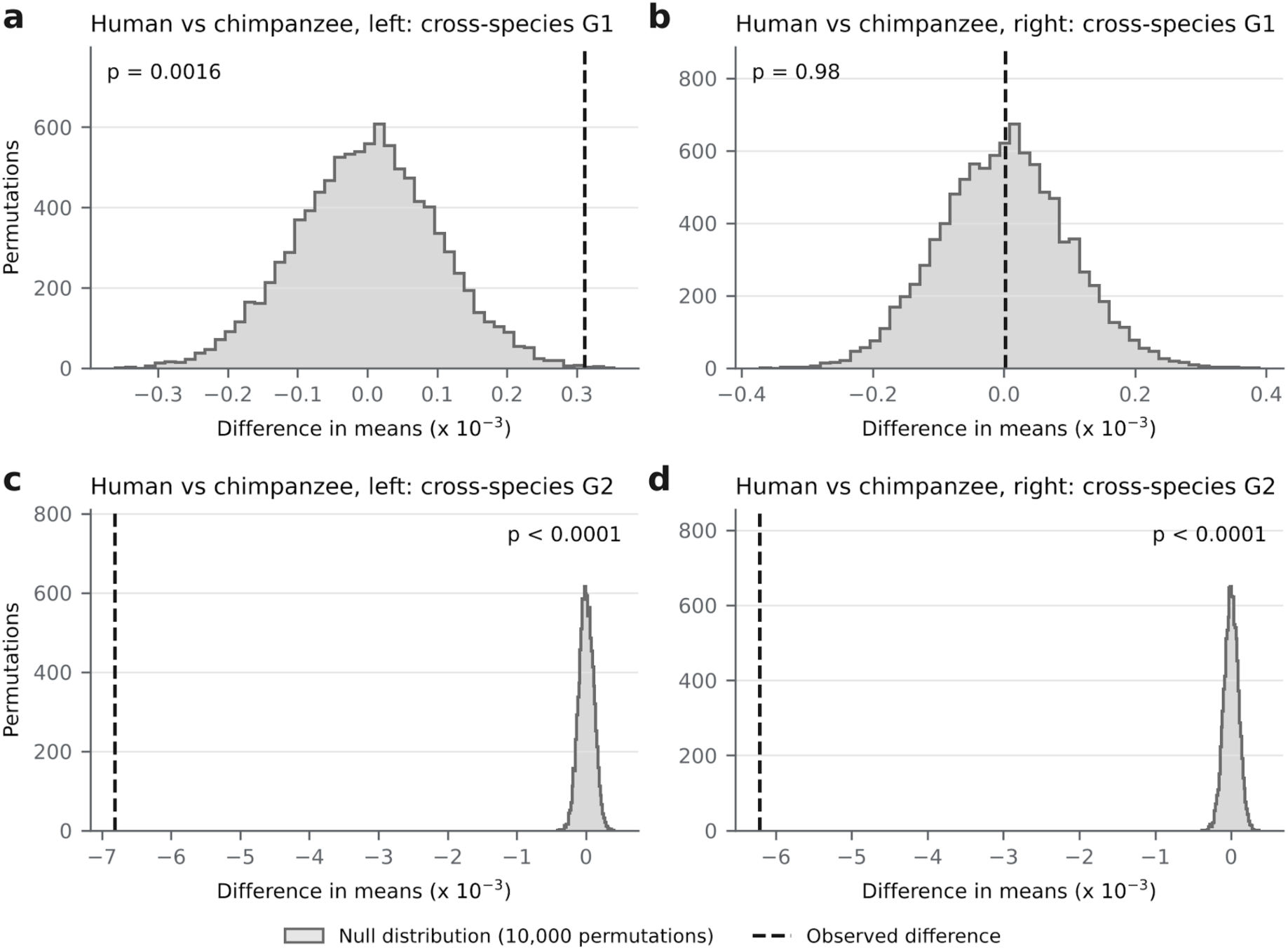
Permutation tests for species divergence in the cross-species space. The first cross-species gradient shows a small difference between species in the left (a; p = 0.0016, d = 0.08, not significant after Bonferroni correction) but not in the right hemisphere (b; p = 0.98). c, d, G2 separates the species in both hemispheres, with large effects of similar size (Cohen’s d = −3.39 left, −3.37 right).

**Table S1.**
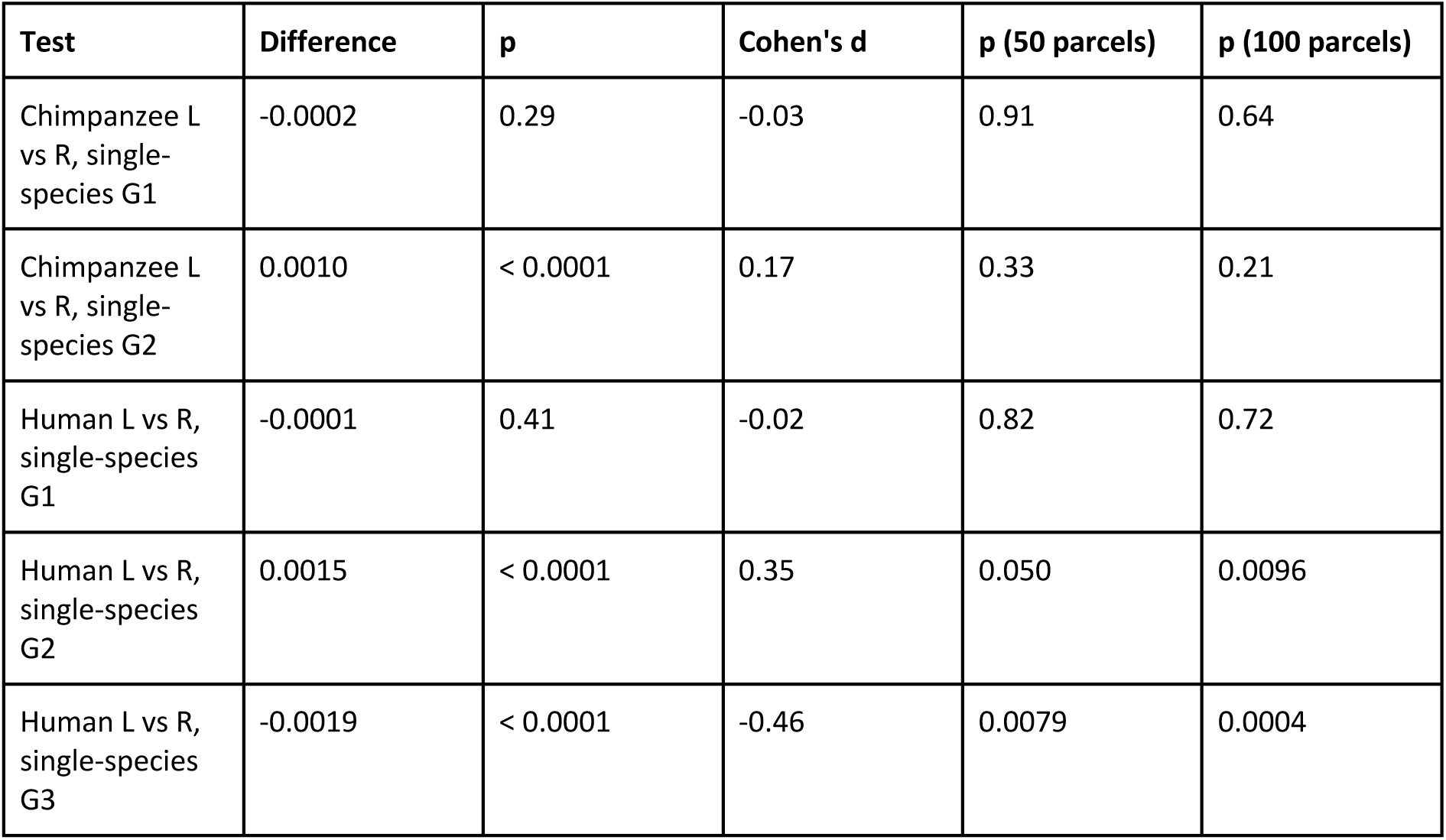
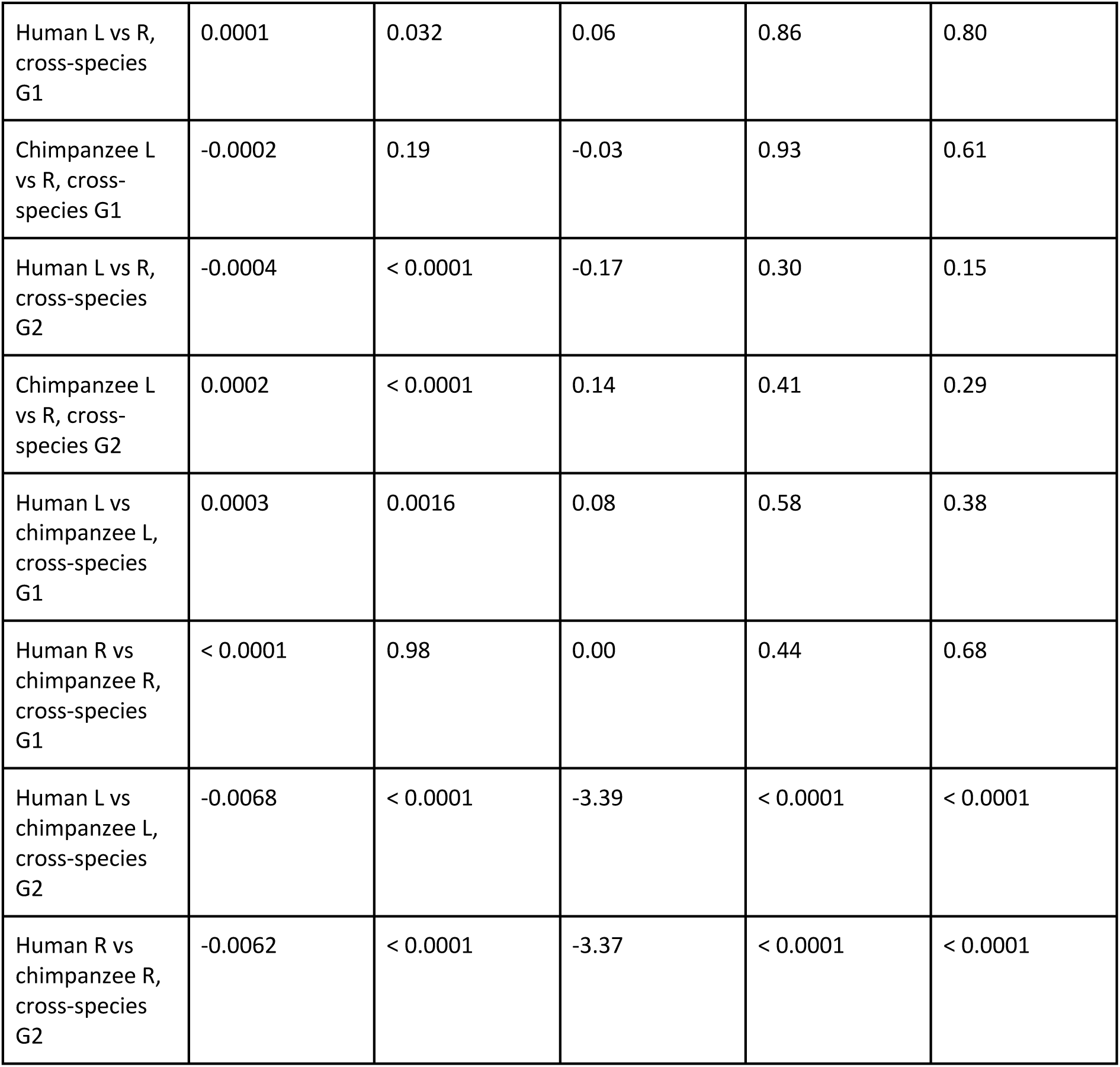
The 13 permutation tests. Difference: mean of the first group minus the mean of the second. p: two-sided permutation p-value (10,000 permutations with a fixed random seed). The last two columns repeat each test on the means of 50 and 100 spatially contiguous parcels per hemisphere.

